# Relish-dependent defence against Rickettsiales with diverse cell wall architectures is largely independent of canonical peptidoglycan recognition in *Drosophila melanogaster*

**DOI:** 10.64898/2026.12.19.775424

**Authors:** Magda Rogowska van der Molen, Fátima Burgos, Beitong Gao, Constanza Martinez-Valdebenito, Filomena Gallo, Panjaporn Chaichana, Lison Cancade-Veyre, Bosco Jose, Brian P. Lazzaro, Jelle van den Ameele, Jeanne Salje

**Affiliations:** Cambridge Institute for Medical Research, University of Cambridge, UK; Department of Clinical Neurosciences and MRC Mitochondrial Biology Unit, University of Cambridge, UK; Department of Entomology, Cornell University, USA; Department of Biochemistry, University of Cambridge, UK; Department of Pathology, University of Cambridge, UK; Microscopy Bioscience Platform, School of Biological Sciences, University of Cambridge, UK; Departamento de Enfermedades Infecciosas e Inmunología Pediátricas, División de Pediatría, Escuela de Medicina, Pontificia Universidad Católica de Chile, Diagonal Paraguay 362, Santiago, Chile

**Keywords:** Rickettsiales, *Drosophila*, Peptidoglycan, innate immunity, Relish, IMD

## Abstract

Obligate intracellular bacteria replicate exclusively within eukaryotic cells, where they must balance maintaining the cellular structures required for growth with avoiding detection by host innate immune systems. Members of the order Rickettsiales are important arthropod-borne pathogens that include the agents of scrub typhus, spotted fever typhus, ehrlichiosis and anaplasmosis. Although these pathogens share a common intracellular lifestyle, they exhibit substantial differences in cell envelope architecture. *Rickettsia* species (spotted fever typhus, murine typhus) encode the machinery required to synthesise a classical Gram-negative peptidoglycan cell wall, *Orientia* (scrub typhus) builds a highly reduced peptidoglycan-like structure, and *Ehrlichia* (Ehrlichiosis) completely lacks the genes required for peptidoglycan synthesis. How these differences influence innate immune recognition has remained largely unknown. Activation of the *Drosophila melanogaster* immune system is largely based on peptidoglycan recognition, so we sought to test how differences in peptidoglycan content between representatives of these three major groups influence host detection and immune control. We found that *D. melanogaster* mutants lacking the NF-κB transcription factor Relish were more susceptible to infection by all three bacterial species, demonstrating an important role for Relish-dependent immunity in controlling these infections. Loss of functional Relish increased bacterial growth, reduced anti-microbial peptide expression and decreased fly survival. However, loss-of-function mutations in the extracellular and intracellular peptidoglycan receptors PGRP-LC and PGRP-LE, which are canonically expected to initiate IMD signalling, produced only modest phenotypes and failed to account fully for immune control, even during infection with a peptidoglycan-containing *Rickettsia* species. These findings suggest that canonical peptidoglycan sensing is not the primary driver of Relish-dependent immunity in this system and indicate that additional mechanisms may contribute to Relish activation during infection with obligate intracellular bacteria.

**Author Summary:** Intracellular bacteria present a particular challenge to the immune system because they replicate inside host cells, where they are shielded from detection by much of the eukaryotic immune recognition machinery. Members of the bacterial group Rickettsiales cause a number of important human diseases, including scrub typhus, spotted fever and ehrlichiosis. Although these bacteria share a similar intracellular lifestyle, they differ substantially in the structure of their cell walls, including whether or not they produce peptidoglycan, which is a major target of antibacterial immune recognition.

We used the fruit fly *Drosophila melanogaster* to investigate how the pathogen differences in cell wall influence host immune defence. Surprisingly, we found that the classical receptors responsible for detecting bacterial peptidoglycan played only a limited role in controlling infection, even for bacteria that possess a conventional cell wall. In contrast, the immune regulator Relish was critical for restricting bacterial growth and protecting infected flies across all three bacterial groups.

These findings suggest that intracellular bacteria can activate antibacterial immune responses through mechanisms that do not depend primarily on classical peptidoglycan recognition. Understanding these alternative mechanisms may help explain how animals recognise and control intracellular bacteria.

## Introduction

The Rickettsiales are an order of obligate intracellular bacteria that includes numerous arthropod-associated species, some of which cause important human and animal diseases [1,2]. Bacteria within the families Rickettsiaceae and Anaplasmataceae exhibit considerable diversity in their host range, cell tropism, intracellular replicative niches and pathogenic potential [1,3]. Despite sharing an obligate intracellular lifestyle, these bacteria have evolved very different cell envelope architectures. One particularly striking difference is their ability to synthesise a peptidoglycan cell wall, raising questions about the evolutionary pressures that have driven these differences and their consequences for immune recognition by vertebrate and arthropod hosts.

Peptidoglycan is the major structural component of the bacterial cell wall, conferring rigidity and protection against osmotic pressure. It is also a highly immunogenic molecule, recognised by conserved components of the innate immune systems of both vertebrates and invertebrates [4]. Peptidoglycan is unusual in the Rickettsiales, with some species such as *Rickettsia* spp. retaining the machinery required to synthesise a relatively canonical peptidoglycan structure [4,5]. Others, such as *Orientia tsutsugamushi,* have lost key components of the biosynthetic machinery, including the Class A penicillin-binding proteins, and produce a minimal peptidoglycan-like structure [6,7]. Still others, such as *Ehrlichia* spp. lack the genetic capacity to synthesise a conventional peptidoglycan sacculus altogether [8]. The reduction or loss of peptidoglycan may represent an adaptation to the intracellular environment, where the host cell provides some protection against osmotic stress and reduced bacterial cell wall material may limit immune detection [4].

*Drosophila melanogaster* provides a well-characterised and genetically tractable model for investigating bacterial immune recognition [9,10]. Unlike vertebrates, which have the capacity to recognize a breadth of distinct bacterial components, *Drosophila* relies heavily on peptidoglycan recognition. The availability of well-characterised immune-deficient mutant lines makes it possible to distinguish the contributions of the bacterial recognition step, downstream immune signalling and antimicrobial effector activity. Although *Drosophila* is not a natural host for the three Rickettsiales species investigated here, arthropods are central to the biology of this bacterial order, including the widespread Anaplasmataceae endosymbiont *Wolbachia* [11]. We therefore sought to exploit the simplicity of antigen recognition in a *Drosophila* model to investigate how differences in bacterial peptidoglycan biosynthesis influence immune activation and control of intracellular infection.

The two principal *Drosophila* antibacterial immune signalling pathways are IMD and Toll. The IMD pathway is activated predominantly through recognition of diaminopimelic acid (DAP)-type peptidoglycan, characteristic of most Gram-negative bacteria, by the peptidoglycan recognition receptors PGRP-LC and PGRP-LE [12,13]. PGRP-LC is a membrane-associated receptor, whereas PGRP-LE can recognise peptidoglycan within the cytoplasm, making it particularly relevant to the recognition of intracellular bacteria. Activation of these receptors initiates a signalling cascade involving IMD, FADD, Dredd and the IKK complex, ultimately leading to cleavage and activation of the NF-κB transcription factor Relish. In contrast, the Toll pathway is activated following recognition of Lys-type peptidoglycan, characteristic of many Gram-positive bacteria and some fungal components, triggering extracellular signalling cascades that result in processing of the Toll ligand Spätzle [14,15]. Toll signalling activates the transcription factors Dif and Dorsal. Both pathways induce the expression of antimicrobial peptides (AMPs), including Diptericin, Attacin, Cecropin, Defensin, Metchinikowin, and Drosomycin, which contribute to the control of bacterial and fungal infections.

Ticks provide an example of bacterial immune recognition beyond peptidoglycan. In *Ixodes scapularis*, the CD-36 like scavenger receptor Croquemort binds the lipid ligand 1-palmitoyl-2-oleoyl-sn-glycero-phosphoglycerol (POPG) and regulates IMD-like and JNK signalling [16]. Although peptidoglycan recognition is the best-characterised mechanism of IMD pathway activation, increasing evidence indicates that Relish can also be activated through alternative signalling pathways. In particular, the cyclic GMP–AMP synthase-like receptor (cGLR)–STING pathway can activate Relish independently of classical PGRP-mediated IMD signalling [17–20]. However, how obligate intracellular bacteria are recognised by the arthropod immune system, particularly those with highly reduced or absent peptidoglycan, remains poorly understood.

In this study, we established *Drosophila* infection models for three Rickettsiales species with contrasting peptidoglycan biosynthetic capacities: *Rickettsia rhipicephali*, *Orientia tsutsugamushi* and *Ehrlichia minasensis*. Using a series of immune-deficient mutant lines, we investigated the contributions of canonical peptidoglycan recognition receptors, downstream immune signalling components and antimicrobial peptides to the control of infection. Unexpectedly, we found that Relish was critical for restricting all three bacterial species, despite only limited contributions from the canonical peptidoglycan receptors PGRP-LC and PGRP-LE. These findings suggest that Relish-dependent defence can occur largely independently of canonical peptidoglycan recognition.

## Results

### A Drosophila infection model reveals differences in responses to infection with Orientia tsutsugamushi and Rickettsia rhipicephali

We developed a *Drosophila melanogaster* infection model using *Orientia tsutsugamushi* and *Rickettsia rhipicephali*. We explored different methods of bacterial inoculation, including oral infection, septic pinprick and microinjection (data not shown) [21], and found that only microinjection produced robust and reproducible infection. We therefore used this method throughout the study. Bacteria were injected into the fly thorax using a microinjector, and bacterial load and fly survival were monitored over nine days. We found that both *Orientia* and *Rickettsia* were able to replicate in flies, as indicated by an increase in bacterial genome copy number measured by qPCR over time (Fig. 1A). Infection with either species also resulted in reduced fly survival compared with mock-infected controls (Fig. 1B).

**Figure 1.**
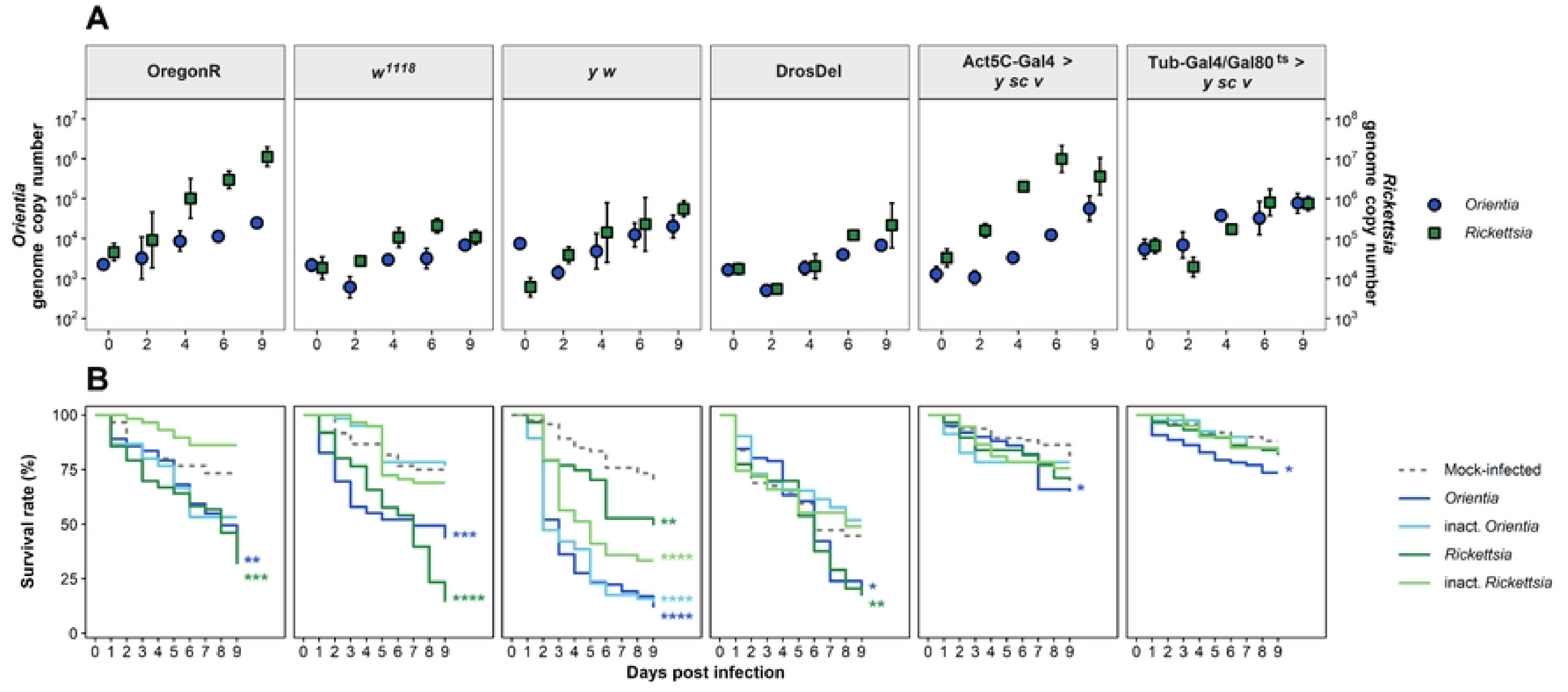
A Drosophila infection model reveals differences in responses to infection with *Orientia tsutsugamushi* and *Rickettsia rhipicephali.* A.Bacterial growth over 9 days following infection with *Orientia tsutsugamushi* strain TA686 (blue) or *Rickettsia rhipicephali* (green) in six genetic backgrounds: *OregonR*, *w^1118^, y w*, *DrosDel*, Act5C-Gal4 > *y sc v*, and Tub-Gal4/Gal80^ts^ > *y sc v*. Bacterial abundance was quantified with qPCR targeting *Orientia*’s *TSA47* gene and *Rickettsia*’s 17 kDa *htrA* gene and is shown as copy number at 0, 2, 4, 6, and 9 days post infection. Points represent mean of three replicates measurements, each replicates consisting of 5 pooled flies, error bars indicate back-transformed mean ± SD calculated on log_10_-transformed values. The left and right logarithmic y-axis indicate *Orientia* and *Rickettsia* copy number, respectively. B. Survival of flies from the corresponding genetic backgrounds over 9 days following infection. Dark blue and dark green curve represent infection with live *Orientia* and *Rickettsia*, respectively; light blue and light green curve represent the corresponding heat-inactivated bacteria. For each species, the live and heat-inactivated bacteria were matched for bacterial dose. Dashed grey curve represent mock-infected controls. Survival curves show data pooled from two independent experiments, with an average of approximately 100 flies was analysed per survival group. Survival is expressed as the percentage of flies remaining alive. Asterisks indicate difference in live or heat inactivated infection relative to the mock-infected flies of the same genetic background, assessed using log-rank tests without correction for multiple comparisons: *p < 0.05, **p < 0.01, ***p < 0.001, and ****p < 0.0001.

We compared bacterial growth and fly survival across six different fly genetic backgrounds, Oregon R, *w1118, y w,* DrosDel, Act5C-Gal4>*y sc v* and Tub-Gal4/Gal80^ts^>*y sc v,* to determine the influence of host genotype on infection outcome (Fig. 1). We observed substantial differences between backgrounds, with Oregon R and Act5C-Gal4 allowing nearly 1000-fold proliferation of *Rickettsia* and more than 10-fold proliferation of *Orientia*. In contrast, both bacterial species proliferated less than 10-fold in *w^1118^*, *y w*, DrosDel and Tub-Gal4/Gal80 *D. melanogaster* genotypes, yet *w^1118^* and *y w* also exhibited substantial mortality. In *w^1118^* flies, reduced survival was observed only following injection with live bacteria, whereas in *y w* flies, heat-inactivated bacteria also caused significant mortality. These observations suggest that host genetic background influences both the ability to restrict bacterial growth and the consequences of infection for host survival. We contrasted bacterial growth in male versus female flies across the six genetic backgrounds following *Orientia* infection and observed only modest differences between sexes (Supplementary Fig. 1). We therefore used random mixed-sex populations for subsequent experiments.

### Drosophila strains exhibit distinct Relish and AMPs expression during infection with Orientia and Rickettsia

We first asked whether infection with *Orientia* and *Rickettsia* induced expression of *relish*, which encodes a key NF-κB transcription factor in the *Drosophila* IMD pathway, and whether infection also induced the expression of antimicrobial peptides (AMPs). We isolated RNA from four different *D. melanogaster* genotypes infected with *Orientia* or *Rickettsia* and measured *relish* transcript levels at time points between 3 and 48 hours post-infection, compared with mock-infected controls (Fig. 2A). Both bacterial species induced *relish* expression, although the timing and magnitude of induction varied between fly backgrounds. Following *Orientia* infection, *relish* expression peaked at 6 hours in Oregon R and at 24 hours in *w^1118^*, *y w,* and *y sc v* flies. The strongest induction was observed in *w^1118^* flies, in which *relish* expression increased more than tenfold relative to mock-infected controls at 24 hours post-infection, whereas only modest induction was observed in *y w* flies. Following *Rickettsia* infection, *relish* expression peaked at 6 hours in Oregon R and *w^1118^*, and at 24 hours in *y sc v*, whilst no induction was detected in *y w*.

**Figure 2.**
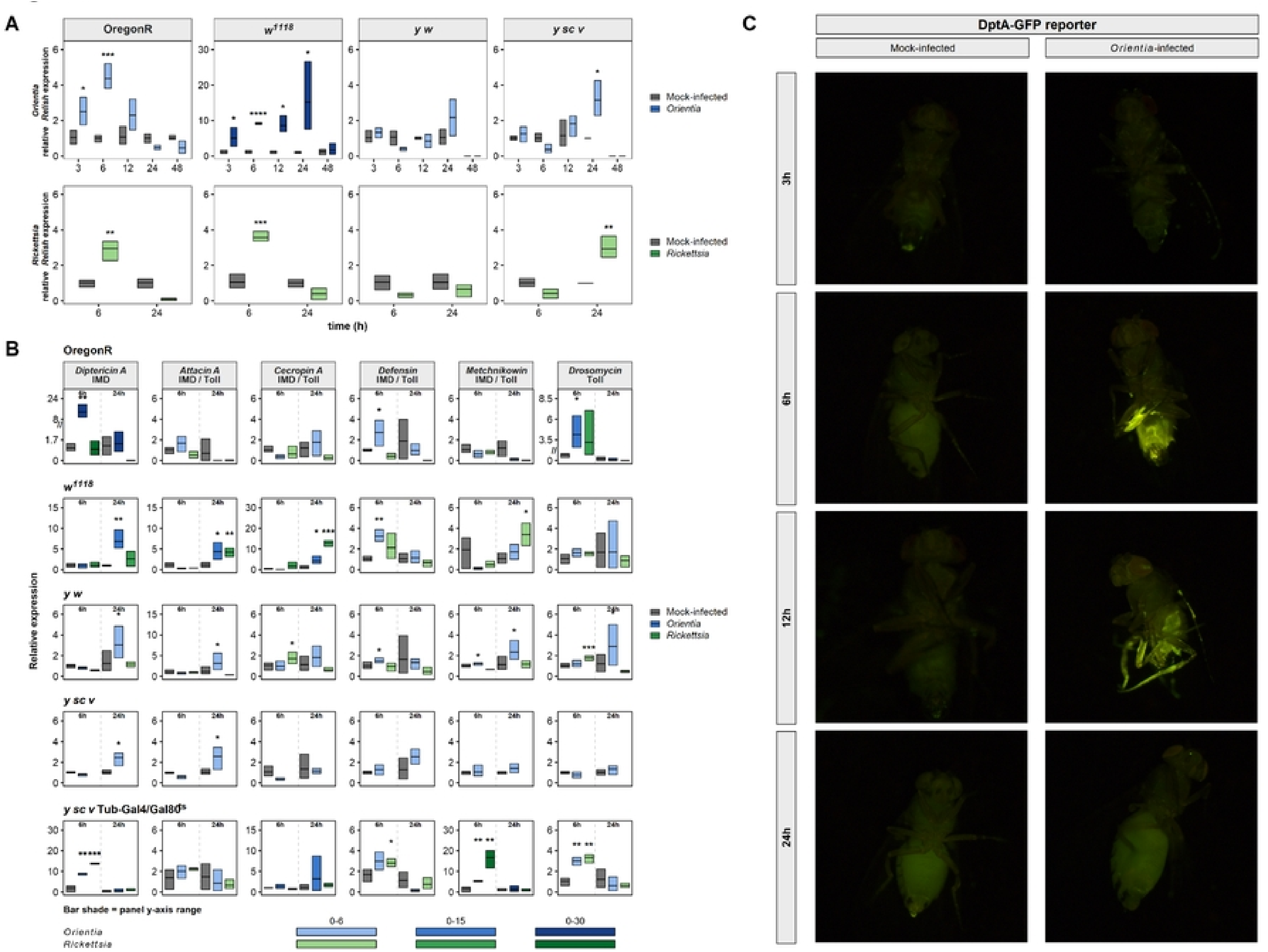
Drosophila strains exhibit distinct Relish and AMPs expression during infection with *Orientia* and *Rickettsia.* A. Relative expression of *Relish* in four genetic backgrounds, *OregonR*, *w^1118^*, *y w*, *y sc v* following infection with *Orientia* or *Rickettsia*. Expression was assessed at 3, 6, 12, 24, and 48h after *Orientia* infection and at 6 and 24h after *Rickettsia* infection. *Relish* expression was normalized to *RP49* housekeeping gene. Infected flies are shown alongside the corresponding mock-infected controls for each genetic background and time point. B. Relative expression of six antimicrobial peptide (AMP) genes at 6 and 24h following infection in five genetic backgrounds. Genes are arranged from left to right spanning IMD and Toll pathways as *Diptericin A*, *Attacin A*, *Cecropin A*, *Defensin*, *Metchnikowin* and *Drosomycin*. Dashed vertical lines separate the two sampling times. For A and B, each condition and time point comprises three biological replicates, each consisting of 10 flies. Floating bars span the minimum and maximum measured values, with a horizontal line indicating the arithmetic mean. Grey bars represent mock-infected controls, blue bars represent *Orientia*-infected flies, and green bars represent *Rickettsia*-infected flies. Darker blue and green shades indicate panels with higher y-axis ranges, as defined in the shade key. Shading represents the panel scale rather than individual bar height. Statistical comparisons were performed against the corresponding mock-infected control within each genetic background and time point using one-tailed, unpaired Student’s t-tests assuming equal variances, without correction for multiple comparisons: *p < 0.05, **p < 0.01, ***p < 0.001, and ****p < 0.0001. C. Images of the DptA-GFP reporter flies in the *w^1118^* genetic background at 3, 6, 12, and 24h following mock treatment (left) or *Orientia* infection (right). GFP fluorescence reports *Diptericin A* promotor activity. Twenty flies were examined, and representative images are shown.

We next asked whether infection induced expression of AMPs, which are regulated by the IMD and Toll pathways [22,23]. We measured transcript levels of *diptericin A*, *attacin A*, *cecropin A*, *defensin*, *metchnikowin* and *drosomycin* in five different fly backgrounds, comparing infected and mock-infected flies (Fig. 2B). Both bacterial species induced expression of several AMPs, although the magnitude ranged from 0 to ∼20x increase, with peaks at 6 or 24 hours, with differences observed among bacterial species, fly backgrounds and individual AMPs. Oregon R, *w^1118^* and *y sc v* Tub-Gal4/Gal80^ts^ flies generally exhibited stronger AMP induction than *y w* and *y sc v* flies. In Oregon R, *Orientia* induced higher expression of *diptericin A* and *defensin* at 6 hours post-infection than *Rickettsia*, whereas in *w^1118^* flies, *Rickettsia* induced higher expression of *cecropin A*, and *metchnikowin* at 24 hours post-infection than *Orientia*.

We also monitored *diptericin A* induction using a Dpt-GFP reporter fly infected with *Orientia* (Fig. 2C). Clear reporter induction was observed at 6 and 12 hours post-infection but was no longer detectable at 24 hours, despite bacteria remaining present at this time (Fig. 1). Together, these data show that *Orientia* and *Rickettsia* induce transcription of *relish* and multiple AMP genes during infection, with responses that vary according to bacterial species and host genetic background.

### Relish restricts bacterial growth and contributes to host survival during infection with Orientia, Rickettsia and Ehrlichia

Having demonstrated induction of *relish* expression during *Drosophila* infection with *Orientia* and *Rickettsia*, we next asked whether Relish contributes to restricting bacterial growth. We expanded our analysis to include a third Rickettsiales species, *Ehrlichia minasensis*, which lacks the genes required for conventional peptidoglycan synthesis and would therefore not be expected to activate the IMD pathway through canonical peptidoglycan recognition. We measured bacterial load and fly survival in a homozygous loss-of-function *relish* mutant, in flies with ubiquitous RNAi-mediated knockdown of *relish*, and in flies overexpressing Relish using the Gal4-UAS system (Fig. 3A, B). In each case, bacterial load and survival were compared with the corresponding control fly background.

**Figure 3.**
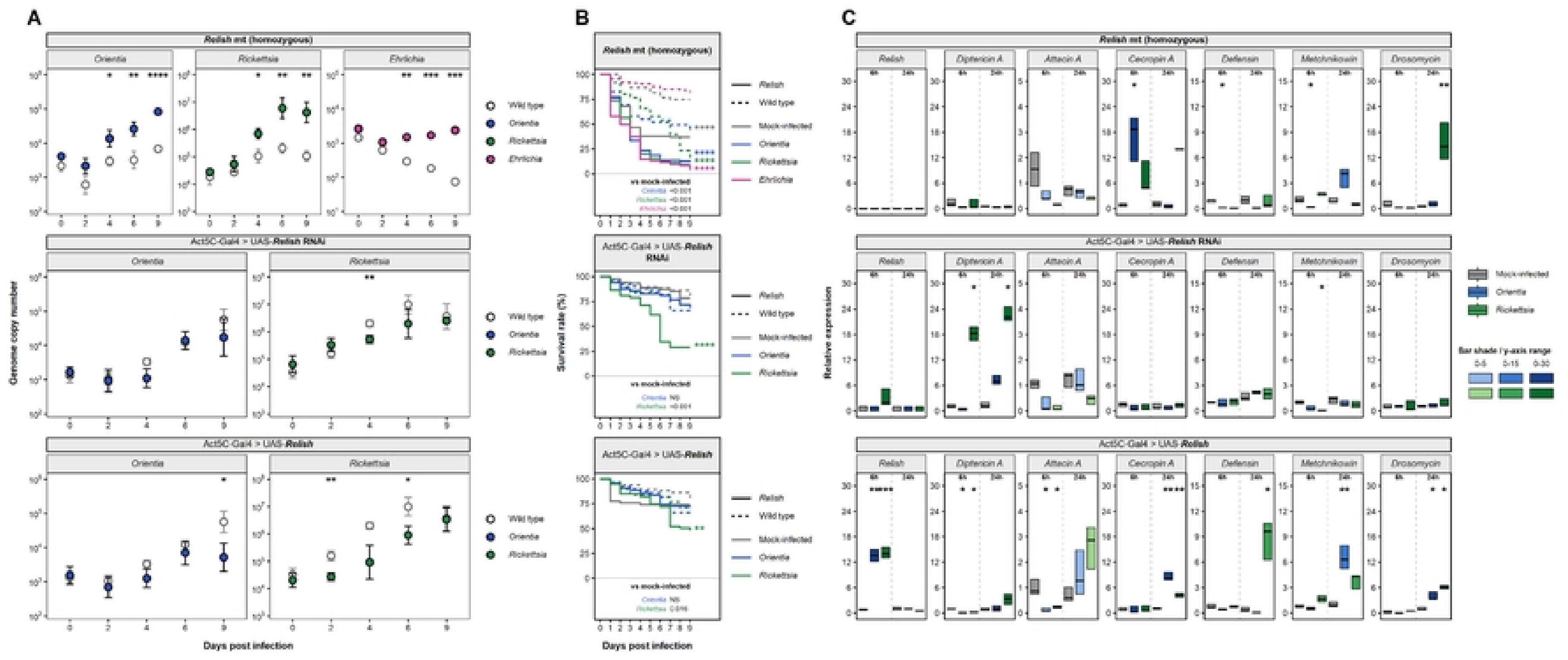
Relish restricts bacterial growth and contributes to host survival during infection with *Orientia, Rickettsia* and *Ehrlichia.* A. Bacterial growth in homozygous *Relish* mutants, *Relish* knockdown, and *Relish*-overexpressing flies compared with their corresponding wild-type controls. RNAi and overexpression were driven by Act5C-Gal4. The homozygous mutant, RNAi and overexpression experiments used different genetic backgrounds, ie. *w1118* (mutant) and *y sc v* Act5C-Gal4 (RNAi and overexpression). Bacterial copy numbers were measured at 0, 2, 4, 6, and 9 days following infection with *Orientia, Rickettsia*, and *Ehrlichia*. Filled symbols represent the indicated *Relish* genotype, and open symbols represent the corresponding control background. Points represent geometric means of three replicates measurements with five flies per replicate; error bars indicate back-transformed mean ± SD calculated on log_10_-transformed values. Asterisks indicate differences between the experimental genotype and its corresponding control at the same time point, assessed using two-sided Welch’s t-tests on log_10_-transformed copy numbers. B. Survival of the corresponding experimental and control flies over 9 days following infection. Solid curves represent the indicated *Relish* genotype, and dashed curve represent the corresponding wild-type background. Grey curve represent mock-infected flies. Asterisks besides the curves indicate experimental genotype versus background-matched control under the same infection condition, assessed using log-rank tests. P-values in the tables beneath the curve indicate infected versus mock-infected flies within the same indicated *Relish* genotype. Survival was assessed using a minimum of 100 flies per experimental group. C. Relative expression of *Relish* and six antimicrobial peptide genes *Diptericin A*, *Attacin A*, *Cecropin A*, *Defensin*, *Metchnikowin*, and *Drosomycin* at 6 and 24h following *Orientia* and *Rickettsia* infection in homozygous *Relish* mutant, *Relish* knockdown, and *Relish-*overexpressing flies. RT-qPCR measurements were performer using three biological replicates per condition and time point, each consisting of ten flies. Boxes show the interquartile range, with a horizontal line indicating the median. Dashed vertical lines separate the sampling times. Asterisks indicate differences from the corresponding mock-infected control within the same genotype and time point, assessed using two-sided Welch’s t-tests on log_10_-transformed expression values. P-values were not adjusted for multiple comparisons. *p < 0.05, **p < 0.01, ***p < 0.001, and ****p < 0.0001; NS, not significant.

Strikingly, all three bacterial species exhibited a substantial increase in bacterial load in the homozygous *relish* mutant compared with the *w^1118^* control (Fig. 3A, top panel). This was accompanied by reduced fly survival following infection with each of the three species (Fig. 3B, top panel). By contrast, *relish* RNAi flies showed only a modest decrease in *Rickettsia* load at 4 days post-infection, with no detectable change in *Orientia* load. Reduced survival was observed following *Rickettsia* infection. For *Orientia,* genome copy numbers in *relish* RNAi flies did not differ significantly from those in their corresponding controls. In flies overexpressing Relish*, Orientia* genome copy numbers were significantly lower than in the corresponding controls at 9 days post-infection (Fig. 3A, middle and bottom rows). Together with the higher *Orientia* load in homozygous *relish* mutants, this reduction supports a role for Relish in restricting bacterial growth. Relish overexpression also reduced *Rickettsia* load and improved survival following *Rickettsia* infection relative to the corresponding control background. Despite this, survival following *Rickettsia* infection was improved relative to the control background, although mortality was not completely prevented. In contrast, *Orientia* infection did not significantly reduce survival in flies overexpressing Relish. Together, these results demonstrate an important role for Relish in restricting infection and promoting host survival.

We next asked whether loss or increased expression of Relish affected AMP induction during infection. To assess the extent of Relish knockdown and overexpression, we quantified *Relish* transcripts in the mutant, RNAi and overexpression lines by RT-qPCR (Fig. 3C). *Relish* levels were reduced but remained detectable in the RNAi, indicating likely an incomplete knockdown. We measured expression of the same six AMP genes examined in Fig. 2B, following infection with *Orientia* or *Rickettsia* (Fig. 3C and Supp. Fig. 2). Overall, AMP expression was reduced in the *relish* mutant and RNAi lines compared with their corresponding control backgrounds, consistent with a contribution of Relish to AMP induction. However, expression of some AMPs was retained in the absence of functional Relish. Notably, *cecropin A* was strongly induced at 6 hours following infection with both bacterial species in the *relish* mutant, whilst *drosomycin* was strongly induced at 24 hours following *Rickettsia* infection, consistent with potential activation of Toll pathway in the absence of functional Relish. AMP expression was generally higher in Act5C-Gal4 UAS-Relish flies than in Act5C-Gal4 UAS-Relish RNAi flies, although expression levels remained lower than those observed in some of the wild-type backgrounds examined in Fig. 2. These data support a role for Relish in regulating AMP expression during Rickettsiales infection, whilst indicating that some AMP responses can be maintained through Relish-independent mechanisms.

### PGRP-LC and PGRP-LE contribute minimally to control of infection by Orientia tsutsugamushi, Rickettsia rhipicephali and Ehrlichia minasensis

We next investigated the upstream factors involved in Relish activation during Rickettsiales infection in *Drosophila*, focusing on the pathogen recognition receptors that initiate IMD signalling. In conventional IMD signalling, Relish is primarily activated through the IMD pathway following recognition of DAP-type peptidoglycan by the receptors PGRP-LC and PGRP-LE [12,13,24]. PGRP-LC is a membrane-associated receptor, whereas PGRP-LE can detect peptidoglycan within the cytoplasm. We measured bacterial load and fly survival in homozygous PGRP-LC and PGRP-LE mutants, a double mutant lacking both receptors, flies with RNAi-mediated knockdown of either receptor, and flies overexpressing PGRP-LC (Fig. 4A, B).

**Figure 4.**
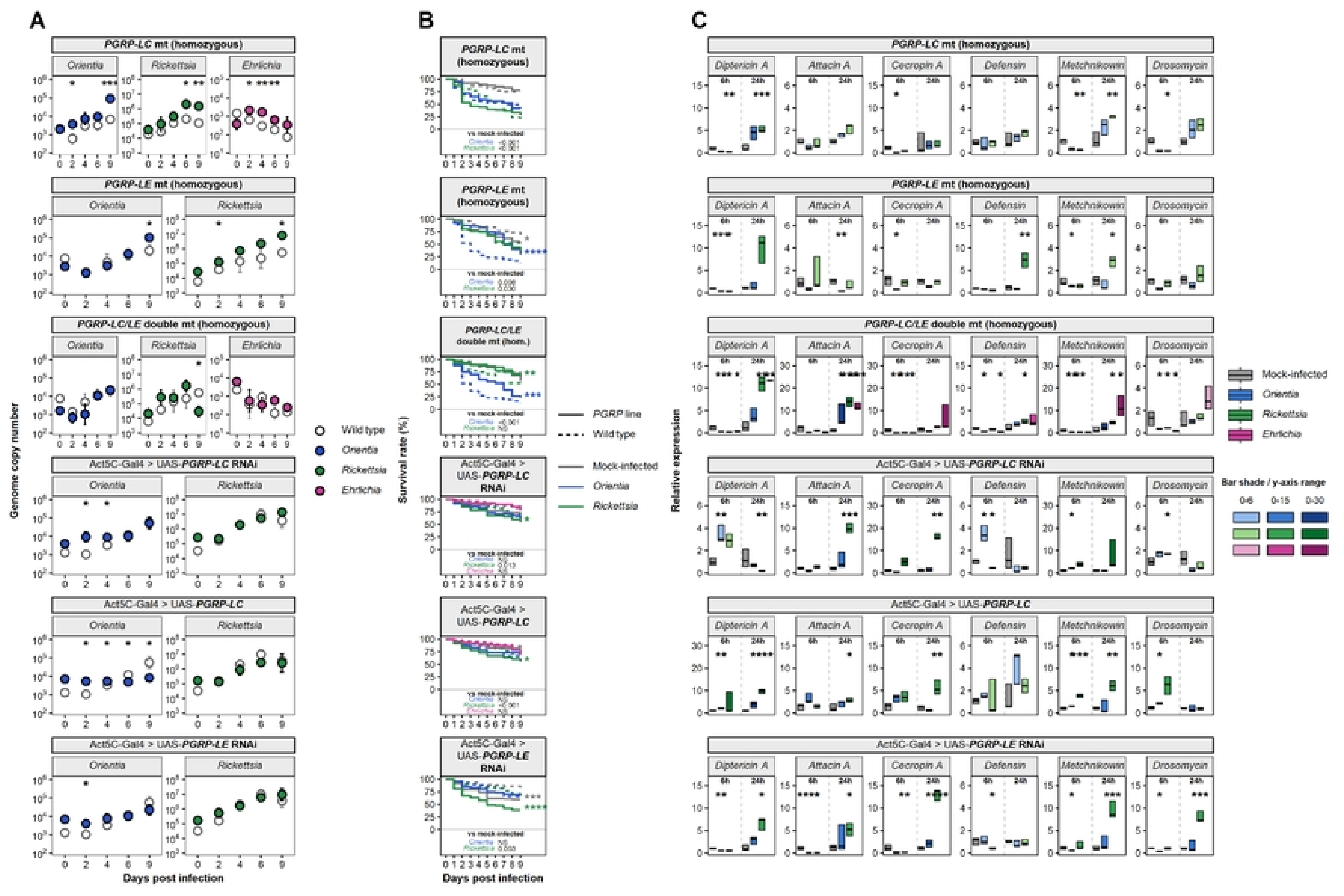
PGRP-LC and PGRP-LE contribute minimally to control of infection by *Orientia tsutsugamushi, Rickettsia rhipicephali* and *Ehrlichia minasensis.* A. Bacterial growth in homozygous PGRP-LC, PGRP-LC/LE double, and PGRP-LE mutants, PGRP-LC and PGRP-LE knockdown flies, and PGRP-LC overexpressing flies compared with their corresponding wild-type controls. RNAi and overexpression were driven by Act5C-Gal4. Bacterial copy numbers were measured at 0, 2, 4, 6 and 9 days following infection with *Orientia* or *Rickettsia*. *Ehrlichia* growth was assessed only in the PGRP-LC single mutant and the PGRP-LC/LE double mutant and their corresponding controls. Filled symbols represent the indicated experimental genotype, and open symbols represent the corresponding control background *w^1118^* for PGRP-LC mutants, *y w* for PGRP-LC/LE and PGRP-LE mutants, and the Act5C-Gal4 background for knockdown and overexpression. Points represent geometric means of three biological replicates, each consisting of five flies; error bars indicate back-transformed mean ± SD calculated on log_10_-transformed values. Asterisks indicate differences between the experimental genotype and its corresponding control at the same time point, assessed using two-sided Welch’s t-tests on log_10_-transformed copy numbers. B. Survival of the corresponding experimental and control flies over 9 days following infection. Solid curve represent the indicated PGRP genotype, and dashed curve represent the corresponding wild-type background. Grey curves represent mock-infected flies. Asterisks beside the curves indicate experimental genotype versus its matched control under the same infection condition (log-rank tests). P-values in the tables below the curves indicate infected versus mock-infected flies within the same experimental genotype. Survival was assessed using a minimum of 100 flies per experimental group. C. Relative expression of six antimicrobial peptide genes Diptericin A, Attacin A, Cecropin A, Defensin, Metchnikowin, and Drosomycin at 6 and 24h following infection with *Orientia* or *Rickettsia* only in each PGRP genotype. RT-qPCR measurements were performed using three biological replicates per condition and time point, each consisting of 10 flies. Boxes show the interquartile range, with a horizontal line indicating the median. Dashed vertical lines separate the sampling times. Grey bars represent mock-infected controls, blue bars represent *Orientia* infection, and green bars represent *Rickettsia* infection. Darker blue and green shades indicate higher panel y-axis ranges, as defined in the shade key. Asterisks indicate differences from the corresponding mock-infected control within the same genotype and time point, assessed using two-sided Welch’s t-tests on log_10_-transformed expression values. P-values were not adjusted for multiple comparisons. *p < 0.05, **p < 0.01, ***p < 0.001, and ****p < 0.0001; NS, not significant.

Unexpectedly, loss of these receptors had only modest effects on bacterial load compared with the corresponding control backgrounds, in contrast to the much stronger phenotype observed in Relish-deficient flies (Fig. 3). Small but statistically significant increases in bacterial load were observed at some time points post-infection in the single PGRP-LC and PGRP-LE mutants, but not in the double mutant. These effects were most pronounced in the PGRP-LC mutant, where increased bacterial loads were observed for all three species, including *E. minasensis*, which lacks the genes required for conventional peptidoglycan synthesis. Consistent with these findings, overexpression of PGRP-LC did not significantly alter *Rickettsia* growth compared with the corresponding wild type, further supporting a limited role for this receptor in restricting Rickettsiales infection. Effects on fly survival were similarly modest. Notably, survival was increased in PGRP-LC/PGRP-LE double mutants following infection with *Orientia* and *Rickettsia,* compared with the corresponding control background.

We next measured AMP expression in the PGRP mutant, RNAi and overexpression lines following infection (Fig. 4C). Expression of all six AMPs was detected in at least some genotypes and time points, demonstrating that AMP induction could still occur in the absence of canonical peptidoglycan recognition through PGRP-LC and PGRP-LE. Notably, *diptericin A* and *attacin A*, which are primarily regulated through the IMD pathway, were strongly induced in the PGRP-LC/PGRP-LE double mutant at 24 hours post-infection, although *diptericin A* induction was lower following *Orientia* infection than following *Rickettsia* infection.

Together, these data show that neither loss nor overexpression of canonical peptidoglycan recognition receptor substantially alters bacterial growth, indicating that PGRP-LC and PGRP-LE make only a limited contribution to restricting infection with these Rickettsiales species, despite the substantial role of Relish. The persistence of AMP induction, including IMD-associated AMPs, in the double mutant suggests that additional mechanisms can contribute to antibacterial immune signalling independently of these two canonical peptidoglycan receptors.

### Antimicrobial peptides contribute to controlling infection with Orientia tsutsugamushi, Rickettsia rhipicephali and Ehrlichia minasensis

Having demonstrated induction of AMPs during infection, we next asked whether these contribute to restricting bacterial growth. To test this, we infected *Drosophila* heterozygous for a deletion of 14 major AMP genes with the three bacterial species. Bacterial loads were consistently increased in these flies compared with the corresponding wild type controls (Fig. 5A), supporting a role for AMPs in restricting infection. However, the effects on fly survival differed depending on the infecting bacterial species. Notably, *Ehrlichia* genome copy numbers were higher in homozygous relish mutants and in flies heterozygous for the AMP deletion than in their corresponding controls. No increase in *Ehrlichia* genome copy number over time was observed in any of the three wild-type backgrounds tested.

**Figure 5.**
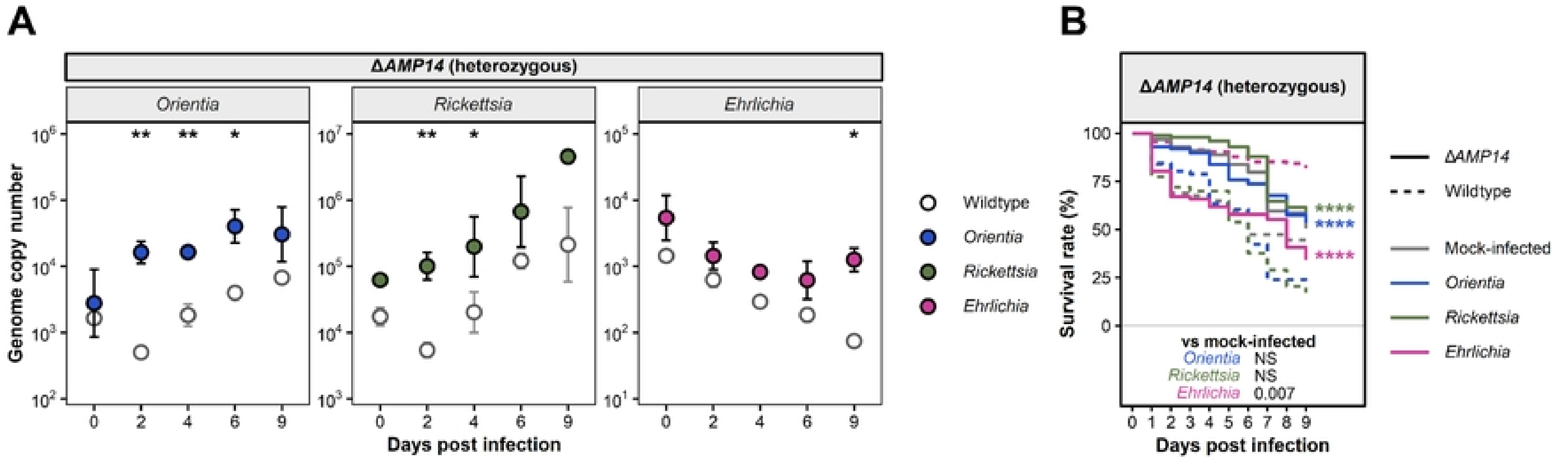
Antimicrobial peptides contribute to controlling infection with *Orientia tsutsugamushi, Rickettsia rhipicephali* and *Ehrlichia minasensis.* A. Bacterial growth in heterozygous ΔAMP14 flies compares with their corresponding wild-type controls. Bacterial copy numbers were measured at 0, 2, 4, 6, and 9 days following infection with *Orientia*, *Rickettsia*, and *Ehrlichia*. Filled symbols represent ΔAMP14 flies, and open symbols represent the corresponding wild-type background *DrosDel* for *Orientia* and *Rickettsia* and *w^1118^* for *Ehrlichia*. Points represent geometric means of three biological replicates, each consisting of five flies; error bars indicate back-transformed mean ± SD calculated on log_10_-transformed values. Asterisks indicate differences between ΔAMP14 mutant flies and their corresponding wild-type controls at the same time point, assessed using two-sided Welch’s t-tests on log_10_-transformed cope numbers. B. Survival of ΔAMP14 and corresponding wild-type flies over 9 days following infection. Solid curves represent ΔAMP14 flies, and dashed curves represent the corresponding wild-type background. Grey curves represent mock-infected flies. Survival curves show data from one biological replicate, with at least 100 flies per experimental group. Survival is expressed as a percentage of the day 0 fly count for each group. Asterisks beside the curves indicate differences between ΔAMP14 flies and their corresponding wild-type controls under the same infection condition, assessed using log-rank tests. The table beneath the curves reports a separate comparison between infected and mock-infected ΔAMP14 flies. Survival was assessed using a minimum of 100 flies per experimental group. P-values were not adjusted for multiple comparisons. *p < 0.05, **p < 0.01, ***p < 0.001, and ****p < 0.0001; NS, not significant.

The effect of reduced AMP biosynthesis on fly survival differed between bacterial species. Survival was reduced following *Ehrlichia* infection but increased following infection with *Orientia* and *Rickettsia* (Fig. 5B). Together, these data suggest that reduced AMP gene dosage compromises bacterial restriction but does not necessarily decrease host survival. The improved survival during *Orientia* and *Rickettsia* infection, despite increased bacterial loads, raises the possibility that AMP-mediated responses may also contribute to immunopathology during infection.

### Spätzle-dependent Toll signalling makes a limited contribution to bacterial restriction

Having demonstrated a role for Relish and AMP expression in controlling infection with *Orientia, Rickettsia* and *Ehrlichia*, but only a limited role for PGRPs, we next sought to test whether the canonical Toll pathway contributes to the host response to Rickettsiales infection. To this end, we measured bacterial load, fly survival and AMP expression in homozygous *Spätzle* mutants, in which canonical Toll signalling is disrupted (Fig. 6).

**Figure 6.**
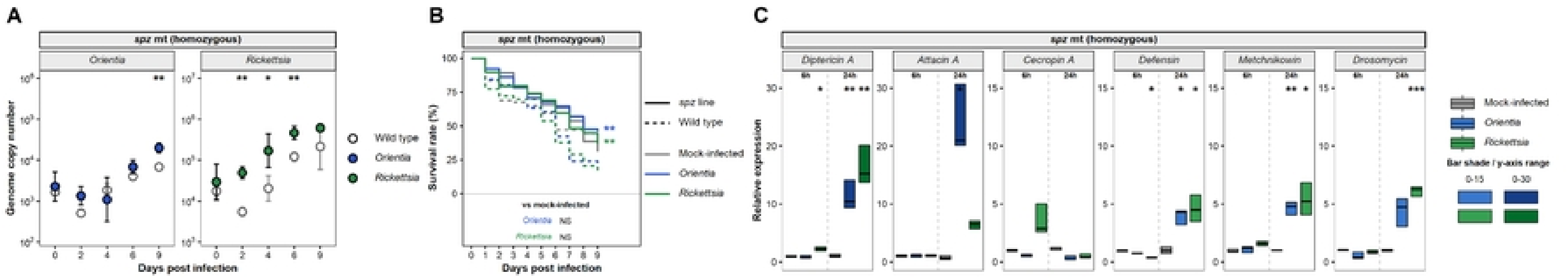
*Spätzle* shapes bacterial growth, host survival, and antimicrobial peptide responses during infection. A. Bacterial growth in homozygous *spätzle* (*spz*). Bacterial copy numbers were measured at 0, 2, 4, 6, and 9 days following *Orientia* and *Rickettsia* infection. Filled symbols represent the experimental genotype, and open symbols represent the corresponding controls. The control for the spz mutants was DrosDel. Points represent geometric means of three biological replicates, each consisting of five flies; error bars indicate back-transformed mean ± SD calculated on log_10_-transformed values. Asterisks indicate differences between the experimental genotype and its corresponding control at the same time point, assessed using two-sided Welch’s t-tests on log_10_-transformed copy numbers. B. Survival of the corresponding experimental and control flies over 9 days following infection. Solid curves represent the experimental genotype, and dashed curves represent its corresponding control genotype listed in panel A. Grey curves represent mock-infected flies. Asterisks beside the curves indicate differences between the experimental genotype and its corresponding wild-type control under the same infection condition, assessed using log-rank tests. Table beneath the curves reports a separate comparison between infected and mock-infected flies within the indicated experimental genotype. Survival was assessed using a minimum of 100 flies per experimental group. C. Relative expression of six antimicrobial peptide genes *Diptericin A*, *Attacin A*, *Cecropin A*, *Defensin*, *Metchnikowin*, and *Drosomycin* and 6 and 24h following *Orientia* or *Rickettsia* infection in homozygous *spz*. RT-qPCR measurements were performer using three biological replicates per condition and time point, each consisting of 10 flies. Boxes show the interquartile range, with a horizontal line indicating the median. Dashed vertical lines separate the sampling times. Grey bars represent mock-infected controls, blue bars represent *Orientia* infection, and green bars represent *Rickettsia* infection. Dashed vertical lines separate the sampling times. Grey bars represent mock-infected controls, blue bars represent *Orientia* infection, and green bars represent *Rickettsia* infection. Darker blue and green shades indicate higher panel y-axis ranges, as defined in the shade key. Asterisks indicate differences from the corresponding mock-infected control within the same genotype and time point, assessed using two-sided Welch’s t-tests on log10-transformed expression values. P-values were not adjusted for multiple comparisons. *p < 0.05, **p < 0.01, ***p < 0.001, and ****p < 0.0001; NS, not significant.

Homozygous *spätzle* mutants exhibited only modest increases in bacterial load following infection with *Orientia* and *Rickettsia.* Interestingly, *drosomycin*, a classical readout of Toll pathway activity, was induced following infection with both bacterial species in homozygous *spätzle* mutants. The persistence of *drosomycin* induction in the absence of functional *Spätzle* suggests that its expression during Rickettsiales infection can be regulated independently of canonical Toll signalling.

Together, these data suggest that *Spätzle*-dependent Toll-associated signalling can influence the response to Rickettsiales infection, although its effects on bacterial restriction are generally modest compared with those observed following loss of Relish. The persistence of AMP induction in homozygous *Spätzle* mutant flies also indicates that some AMP responses can be maintained in the absence of canonical Toll signalling.

### Orientia tsutsugamushi replicates in Drosophila S2 cells and causes nuclear localization of Relish

Propagation of *Orientia* has previously been demonstrated in tick cells [25], but not in *Drosophila* cells. We therefore sought to determine whether *Orientia* could replicate in *Drosophila* S2 cells, providing an *in vitro* model to complement our *in vivo* experiments. Bacterial growth was difficult to quantify by qPCR (Fig. 7A), but could be assessed by quantifying intracellular bacteria using microscopy (Fig. 7A, C). We observed an increase in the number of bacteria per cell over time, consistent with intracellular replication. Immunofluorescence microscopy showed that bacteria were distributed throughout the cytoplasm, resembling their localisation in tick cells rather than the predominantly perinuclear bacterial colonies commonly observed in mammalian cells. Transmission electron microscopy further demonstrated that bacterial morphology was similar to that observed in other host cell types (Fig. 7B).

**Figure 7.**
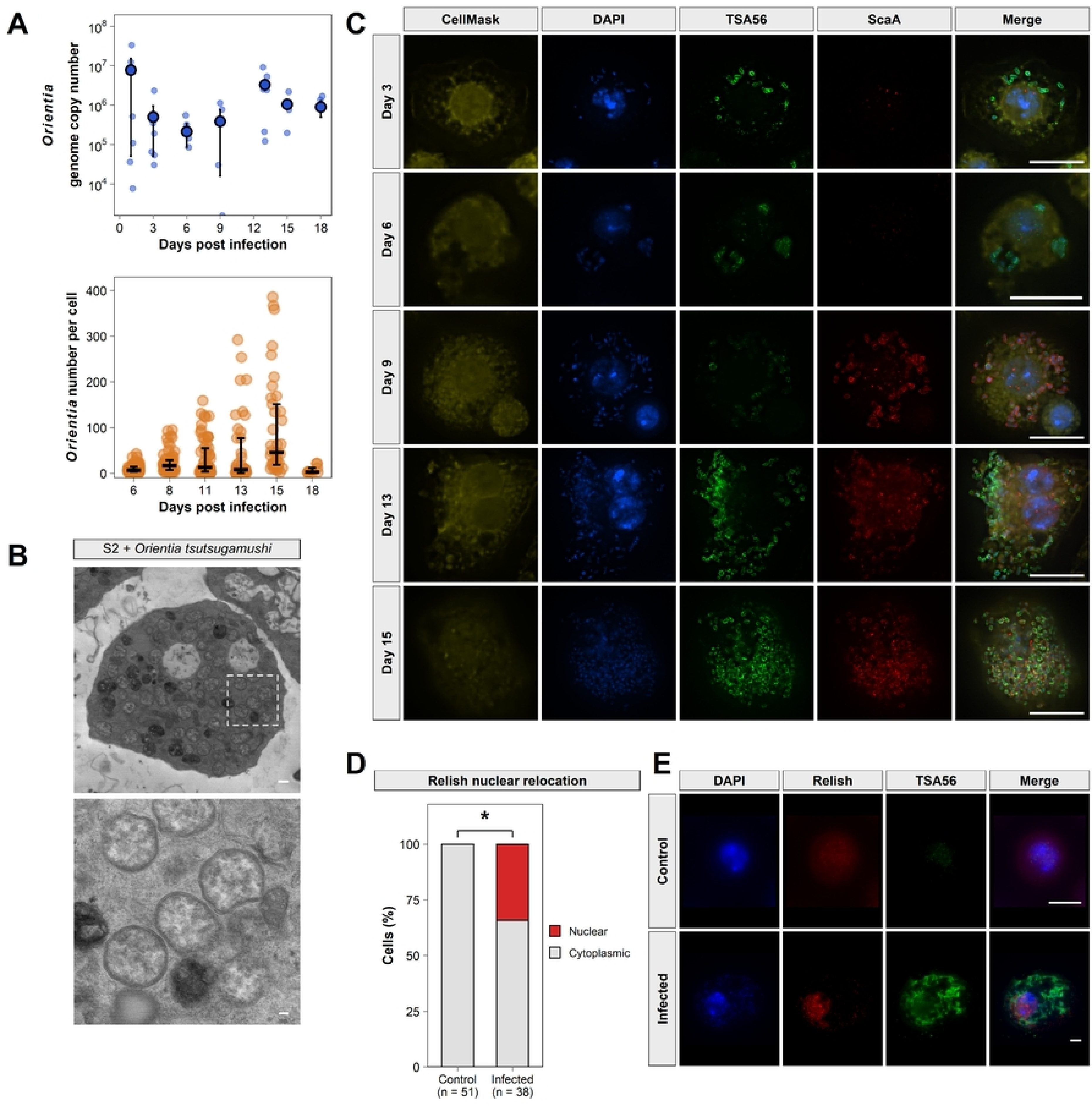
*Orientia tsutsugamushi* replicates in Drosophila S2 cells and causes nuclear localization of relish. A. Growth of *Orientia* in S2 cells, expressed as bacteria copy number over 18 days post infection. Points represent the arithmetic mean of the means from two biological replicates with error bars spanning the two replicates means. Each biological replicate comprised three measurements. Bacterial copy numbers are displayed on a logarithmic scale. Intracellular *Orientia* counts in individal S2 cells at 6, 8, 11, 13, 15 and 18 days post infection. Each point represents the number of bacteria counted in one cell. Black horizontal bars indicate the median, and error bars indicate the interquartile range. Bacteria identified as extracellular were excluded. A minimal of 20 cells were counted for each time point. B. Transmission electron microscopy images of *Orientia*-infected S2 cells six days post infection (MOI 500:1). The left image shows a whole-cell view, and the right image shows an enlarged view of the region indicated by the dashed rectangle. Scale bars: 500 nm in the whole-cell image and 100 nm in the enlarged image. C. Immunofluorescence images of *Orientia*-infected S2 cells at 3, 6, 9, 13 and 15 days post infection. Columns show CellMask staining (yellow), DAPI staining of DNA (blue), anti-TSA56 (green), anti-ScaA (red), and merged images. Scale bars represent 5 µm. D. Nuclear and cytoplasmic localization of Relish in uninfected control and *Orientia*-infected S2 cell cultures. Stacked bars show the percentage of scored cells in each localization category. Nuclear Relish was observed in 13 of 38 cells (34%) in infected S2 cells and in 0 of 51 control cells (*p* = 3.85 × 10⁻⁶, two-sided Fisher’s exact test on pooled cell counts). E. Representative immunofluorescence images of uninfected control and *Orientia*-infected S2 cells six days post-infection. Columns show DAPI-labelled DNA (blue), anti-Relish immunofluorescence (red), and anti-TSA56 immunofluorescence (green). Scale bars represent 5 µm.

We next used immunofluorescence microscopy to determine whether *Orientia* infection induced nuclear localisation of the transcription factor Relish. Nuclear accumulation of Relish was observed in a subset of infected cells, although not all infected cells exhibited this response (Fig. 7D-E). Approximately 34% of infected cells showed nuclear Relish localisation, whereas the majority retained predominantly cytoplasmic Relish localisation. These observations are consistent with activation of Relish in at least some cells during *Orientia* infection and support the findings from our *in vivo Drosophila* infection model.

### Bacterial infection alters immune gene expression in tick cells, and knockdown of TAK1 and Croquemort affects Orientia growth

*Orientia*, *Rickettsia* and *Ehrlichia* are associated with arthropod hosts, whose immune systems differ in important ways from that of *Drosophila* [26]. In particular, ticks encode peptidoglycan recognition protein (PGRP) homologues but lack several components of the canonical IMD pathway, including the transmembrane PGRP receptors and the adaptor proteins IMD and FADD [26–28]. Although ticks retain Relish-dependent immune signalling, a direct link between their PGRPs and Relish activation has not been established. We therefore used a tick cell model to investigate whether infection with these three bacterial species induced expression of genes associated with known arthropod immune pathways, using RT-qPCR (Fig. 8A). All three species induced significant expression of *jun* and *puckered*, consistent with activation of a JNK-associated transcriptional response. In contrast, no significant induction of *croquemort*, *TAK1*, *relish* or *ctenidin* was detected.

**Figure 8.**
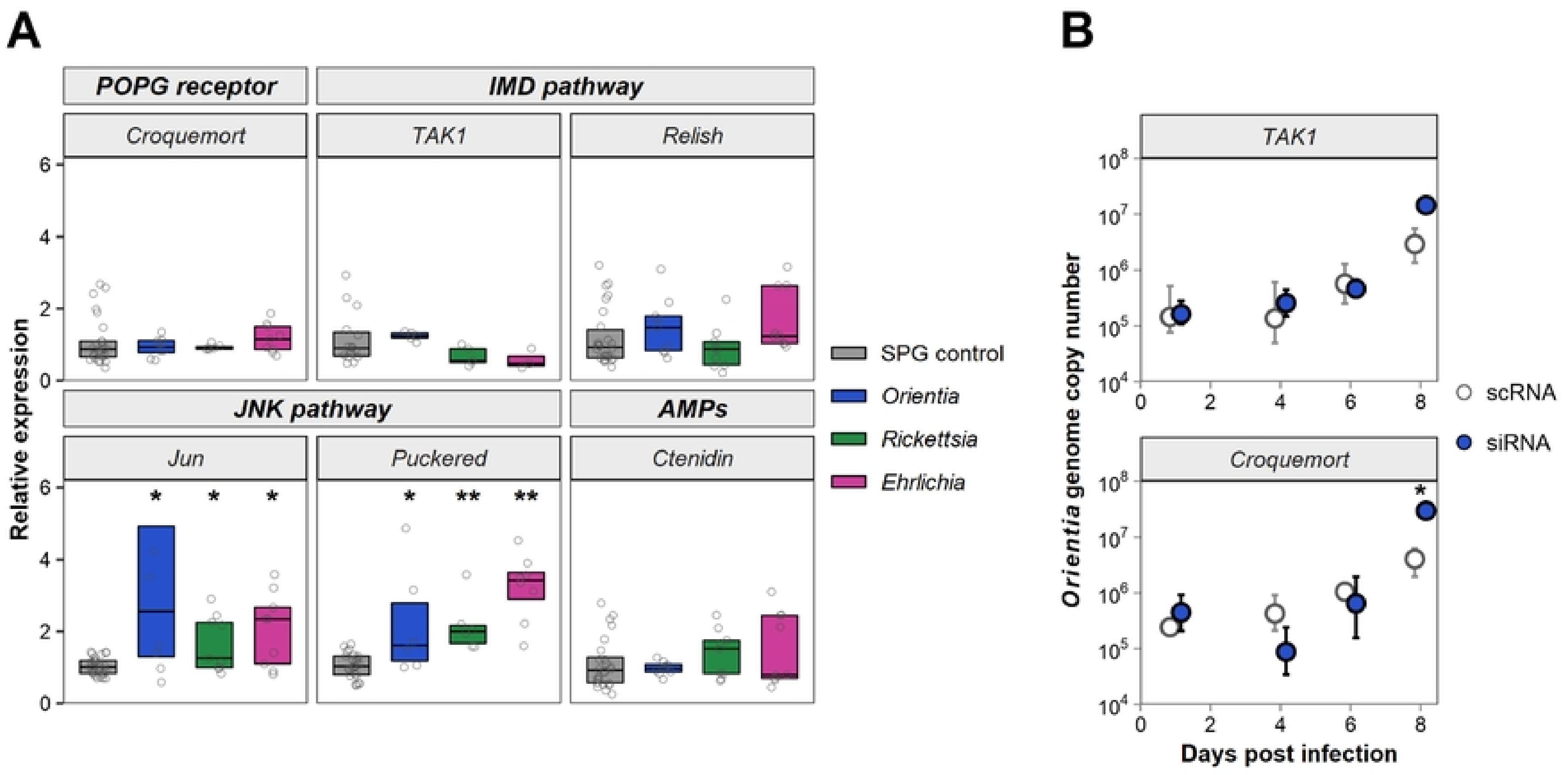
Bacterial infection alters immune gene expression in tick cells, and knockdown of TAK1 and Croquemort affects *Orientia* growth. A. Relative expression of *Croquemort*, *TAK1*, *Relish*, *Jun*, *Puckered* and *Ctenidin* in ISE6 tick cells at 6h following infection with *Orientia*, *Rickettsia* and *Ehrlichia* compared with SPG-treated controls. RT-qPCR measurements were performer using six biological replicates per conditions. Panel headings group the genes by their indicated roles in bacteria recognition, IMD signalling, JNK signalling, and antimicrobial defence. Grey bars represent SPG controls, blue bars represent *Orientia*, green bars represent *Rickettsia*, and magenta bars represent *Ehrlichia.* Small hollow circles show individual biological replicates. Boxes span the interquartile range, and horizontal lines indicate the median. Infected samples were compared with their matched SPG-treated controls using two-sided paired *t-*tests on log2-transformed expression values. Asterisks indicate unadjusted *P* values. B. *Orientia* growth in ISE6 cells following siRNA-mediated knockdown of *TAK1* or *Croquemort* three days post transfection, compared with scrambled RNA (scRNA) controls. Bacterial copy numbers were measured at 1, 4, 6, and 8 days post infection using three biological replicates per condition and time point, were available. Filled blue symbols represent siRNA-treated cells, and open symbols represent scRNA controls. Points show geometric means, and error bars span the minimum and maximum replicates values. Statistical analysis was performer separately for each target using ordinary two-way ANOVA on log_10_-transformed copy numbers, with treatment and time as factors. Asterisks indicate siRNA versus scRNA comparisons at the same time point, with Sidak correction across the four time points within each target. Asterisks denote adjusted p-values: *p < 0.05, **p < 0.01, ***p < 0.001, and ****p < 0.0001; NS, not significant.

We next asked whether Croquemort, a scavenger receptor implicated in tick immune recognition, and TAK1, a signalling kinase involved in immune signalling pathways, contribute to controlling bacterial infection. siRNA-mediated knockdown of either gene resulted in increased *Orientia* loads compared with control-treated cells (Fig. 8B). Together, these results demonstrate that Rickettsiales infection induces JNK-associated immune gene expression in tick cells and suggest that Croquemort and TAK1 contribute to restricting *Orientia* infection, although the downstream mechanisms responsible remain to be determined.

## Discussion

In this study, we investigated the immune response of *Drosophila* to three divergent Rickettsiales species with different peptidoglycan biosynthetic capacities. We found that all three species were strongly restricted by the NF-κB transcription factor Relish, with only modest contributions from the canonical peptidoglycan receptors PGRP-LC and PGRP-LE. Importantly, *Ehrlichia minasensis*, which lacks the genes required for conventional peptidoglycan synthesis, was strongly restricted by Relish. Its genome copy number decreased in the three wild-type control lines, yet this clearance was impaired in homozygous *relish* mutants and in flies with reduced AMP biosynthesis capability. This pattern implicates both Relish and AMPs in restricting *Ehrlichia* and shows that restriction was reproducible across wild-type backgrounds. Together with the limited effects of PGRP-LC and PGRP-LE mutations, including the double mutant in which bacterial restriction was largely maintained and AMP expression was still induced, this suggests that Relish-dependent defence against these pathogens does not necessarily rely on canonical peptidoglycan recognition. Our findings are consistent with an earlier study demonstrating that *Ehrlichia chaffeensis*, which also lacks conventional peptidoglycan biosynthesis, induces AMP expression in *Drosophila* and is restricted by Relish [29]. That study also demonstrated increased susceptibility in *dredd* mutants and showed that heat-inactivated *Ehrlichia* could induce AMP expression, suggesting that immune activation can occur in response to bacterial components without active replication. However, the upstream receptors responsible were not identified. One possible explanation for all these observations is that Relish is activated through alternative, peptidoglycan-independent signalling pathways. The cGLR–STING pathway is a potential candidate, as it can activate Relish independently of canonical PGRP-mediated recognition that has been demonstrated during both viral and bacterial infection in *Drosophila*, including infection with the intracellular bacterium *Listeria monocytogenes* [17,19,30]. Whether this pathway contributes to recognition of Rickettsiales remains to be determined. Importantly, although our findings suggest that Relish activation may occur independently of PGRP-LC/PGRP-LE, they do not exclude a contribution from downstream components of the canonical IMD signalling pathway.

The mechanisms through which intracellular bacteria are recognised by arthropod immune systems remain poorly understood. Intracellular localisation does not necessarily prevent peptidoglycan recognition, as PGRP-LE can detect cytoplasmic *Listeria monocytogenes* and lead to autophagy [31]. The limited contribution of PGRP-LE during Rickettsiales infection therefore suggests that intracellular localisation alone cannot explain the lack of canonical peptidoglycan recognition. Other factors, including the abundance and structure of peptidoglycan fragments, may influence bacterial recognition. Interestingly, control of *Rickettsia*, which retains a relatively conventional peptidoglycan cell wall [7], was not substantially more dependent on PGRP-mediated defence than control of *Orientia* or *Ehrlichia*. One original aim of our study was to use *Drosophila* immune responses as a readout for the relative abundance and immunogenicity of peptidoglycan across Rickettsiales. However, our findings indicate that immune activation cannot be used straightforwardly to infer peptidoglycan abundance. Although *Rickettsia* generally induced strong AMP responses, the substantial differences in bacterial growth, host interactions and infection dynamics between these three species prevent direct conclusions about the contribution of peptidoglycan to these differences.

Ticks and mites have immune systems that differ substantially from those of *Drosophila* [26], and this likely impacts their ability to detect Rickettsiales bacteria. In particular, ticks retain PGRP homologues and Relish-associated immune signalling but lack components of the canonical IMD pathway. A direct connection between peptidoglycan recognition and Relish activation has not been shown and may not exist [26]. Alternative mechanisms of immune activation have been identified in ticks, including responses to bacterial lipids mediated by the scavenger receptor Croquemort [16]. Consistent with a contribution from these alternative immune pathways, we found that knockdown of Croquemort or the signalling kinase TAK1 increased *Orientia* loads in tick cells. We also observed induction of the JNK-associated genes *jun* and *puckered* following infection with all three Rickettsiales species. These results suggest that immune pathways independent of canonical peptidoglycan recognition contribute to restricting Rickettsiales in different arthropod systems.

Our data showed that reduced AMP gene dosage correlated with increased bacterial loads for all three Rickettsiales species. AMPs are generally thought to act against extracellular bacteria, following their secretion into the haemolymph or other extracellular compartments [32], and it is unclear if and how AMPs reach bacteria replicating inside host cells. One particularly interesting candidate is Attacin D, which is affected in our heterozygous AMP mutant and differs from other Attacin members by lacking a conventional signal peptide. Unlike secreted AMPs, Attacin D has been shown to remain within host cells, raising the possibility that it could contribute to defence against intracellular pathogens [33–35]. Another possibility is that AMPs act during transient extracellular stages of infection, when bacteria leave infected cells and spread to new cells. Alternatively, AMPs may act intracellularly although we are not aware of any evidence for this beyond Attacin D. It is also possible that AMPs influence infection indirectly through effects on host physiology or other immune responses. Furthermore, although Relish regulates expression of several AMPs, it also controls a broader transcriptional programme, and our experiments do not establish whether AMPs cause Relish-dependent bacterial restriction directly or indirectly. Identifying the individual AMPs and other downstream effectors involved will help to determine how these intracellular pathogens are controlled.

Interestingly, increased bacterial restriction did not always correspond to improved host survival. Flies heterozygous for deletion of 14 major AMP genes [36] supported higher bacterial loads following infection with all three species, but exhibited improved survival following *Orientia* and *Rickettsia* infection and reduced survival following *Ehrlichia* infection. Similarly, Relish overexpression slightly decreased survival following infection with *Rickettsia*, despite producing a decrease in bacterial load. These observations suggest that bacterial resistance and host tolerance of infection are not always linked. One possible explanation is that immune responses which restrict bacterial growth may also contribute to host pathology, such that reducing some immune effector activities improves survival despite allowing greater bacterial replication. Excessive inflammatory responses are an important component of pathogenesis during mammalian infection with several Rickettsiales species [37], although whether similar mechanisms operate in *Drosophila* remains unknown. Alternatively, differences in survival may reflect the metabolic costs of immune activation or other effects of immune signalling on host physiology. The contrasting responses to *Ehrlichia minasensis* and the other two species suggest that the balance between protective and potentially harmful immune responses may differ between Rickettsiales.

We also observed substantial differences in bacterial loads and survival between different wild-type *Drosophila* genetic backgrounds. For example, OregonR flies generally supported higher bacterial loads than *y w* flies, although these differences did not always correspond to differences in survival. The magnitude and timing of AMP induction also varied substantially between backgrounds, suggesting that variation in immune responses may contribute to differences in bacterial restriction. Natural variation in susceptibility to bacterial infection has previously been described in *Drosophila* [38], and our results extend these observations to obligate intracellular Rickettsiales. These findings also highlight the importance of genetic background when interpreting the phenotypes of immune-deficient mutants, particularly where differences in bacterial load or survival are relatively modest. Furthermore, the weaker phenotypes observed in some RNAi lines compared with the corresponding loss-of-function mutants may reflect incomplete knockdown or differences in GAL4 driver activity.

Our results raise questions about why peptidoglycan has been reduced or lost in some Rickettsiales but not others. The reduction or loss of peptidoglycan in obligate intracellular bacteria has been proposed to represent an adaptation to the intracellular niche by reducing recognition by host innate immune systems [4]. However, our finding that canonical peptidoglycan receptors contribute only modestly to restricting these bacteria, even in *Rickettsia,* which retains a relatively conventional cell wall, raises questions about the importance of peptidoglycan recognition as a selective pressure during Rickettsiales evolution. Although these experiments do not exclude a role for peptidoglycan recognition in natural arthropod or vertebrate hosts, they suggest that reducing peptidoglycan may not necessarily allow these bacteria to evade antibacterial immune responses. Other factors that vary between Rickettsiales species, including the structural requirements of different intracellular and extracellular stages, the metabolic costs of cell wall synthesis, and progressive genome reduction, may therefore have contributed to the evolution of their distinct cell envelopes [39].

In summary, our findings show that Relish plays an important role in restricting diverse Rickettsiales in *Drosophila*, despite a limited contribution from canonical peptidoglycan receptors. Identifying how these bacteria activate Relish will help explain how arthropods recognise intracellular pathogens and may provide insight into the evolutionary pressures that have shaped their cell wall architectures.

## Materials and Methods

### Maintenance of cell lines

*Drosophila melanogaster* embryonic Schneider 2 (S2) cell line was maintained at 28 °C in Schneider’s *Drosophila* Medium (Thermo Fisher Scientific) with 10% fetal bovine serum (FBS; Thermo Fisher Scientific). Cells were grown in T25 flasks and passaged when near 90% confluency. The *Ixodes scapularis* embryo-derived cell line ISE6 was maintained at 32 °C in L-15B300 medium [40] supplemented with 10% tryptose phosphate buffer (TPB), 10% fetal bovine serum (FBS; Thermo Scientific), 2 mM L-glutamine (Sigma-Aldrich), and 0.1% bovine lipoprotein concentrate (MP Biomedicals). Culture media were supplemented with 100 U/mL penicillin and 100 µg/mL streptomycin (Sigma-Aldrich). ISE6 were grown in 2.2-mL volumes in flat-sided cell culture tubes (Nunc) with weekly medium changes and were split every two weeks as described previously [41].

### Bacterial propagation

*Orientia tsutsugamushi* (*Ot*) strain TA686 and *Rickettsia rhipicephali* (*Rr*) were propagated in the mouse fibroblast cell line NCTC clone 929 (L929) purchased from ATCC (Catalogue No. CCL-1) following a previously described protocol [42]. Briefly, L929 cells were seeded in T75 flasks at a density of 3 × 10^6^ cells per flask and incubated overnight before infection. A frozen bacterial stock was thawed and added directly to the flasks. On day 6 post-infection for *Ot*, and day 4 post-infection for *Rr*, the medium was removed, followed by washing with phosphate-buffered saline (PBS; Gibco) once, and the cells were then scraped from the flask. The cells were resuspended in plain Dulbecco’s Modified Eagle Medium (DMEM; Thermo Scientific), transferred to a 2 mL Safe-Lock tube and homogenised using a bead-mill homogeniser (Fisher Scientific, Finland) at a speed of 5 for 1 min. The suspension was then centrifuged at 300 × *g* for 5 min at 4 °C. Supernatant was collected, then centrifuged at 14,000 × *g* for 3 min to pellet the *Ot* bacteria. The bacterial pellet was resuspended in sucrose-phosphate-glutamate (SPG) buffer and stored at -80 °C until use.

*Ehrlichia minasensis* (*Eh*) was propagated in the ISE6 by adding 100 µL of 3-week-old infected ISE6 to uninfected ISE6 cells. On day 21 post-infection, the medium was gently removed by pipetting into a Falcon tube to collect extracellular bacteria (EB). The remaining cells were washed with PBS and scraped to collect intracellular (IB) *Eh*. The cells were transferred to a 2 mL Safe-Lock tube and homogenised using a bead-mill homogeniser at a speed of 5 for 30 sec. The suspension was then mixed with collected spent medium containing EB and then centrifuged at 300 x *g* for 5 min at 4 °C. Supernatant was collected, then centrifuged at 14,000 × *g* for 3 min to pellet the *Eh* bacteria. The bacterial pellet was resuspended in SPG buffer and stored at -80 °C until use.

For the preparation of dead bacterial cultures, a bacterial aliquot resuspended in SPG was removed from -80 °C and subsequently placed in a heat block for 10 min at 95 °C. The boiled bacteria were then injected into flies.

### Drosophila melanogaster strains and husbandry

Flies were maintained at 25 °C, unless otherwise indicated, in vials or bottles containing standard cornmeal medium prepared by the Cambridge Fly Genetics Facility (10.4 g agar, 87.5 g glucose, 75 g cornmeal, 21.7 g yeast and 29.2 mL Nipagin stock solution per litre of water). Flies were transferred to fresh food every 4-5 days. To generate a high number of flies, approximately 15 males and 30 females of each line were allowed to lay eggs in bottles for 2 days, after which the adults were removed. Newly eclosed adults were transferred to fresh food and aged for at least 2 days before injection. All experiments were performed using adults aged 2-10 days post-eclosion.

The IMD pathway mutant lines used were *PGRP-LE^112^* (Bloomington (BDSC) stock no. 33055), *PGRP-LC^Δ5^* (BDSC; 36323), *Rel^E20^ e^s^* (BDSC; 9457), *imd^MI03451^/CyO* (BDSC; 37054), Toll pathway mutants included *dl cn sca/CyO* (dorsal; BDSC; 9319) and *spz^[rm7]^/TM6c*. The *spz^[rm7^* and ΔAMP14 antimicrobial peptide mutant stocks were gifted by Mark Hanson (MH). Control backgrounds included Oregon R (If/CyO; gifted by Hansong Ma), *w^1118^* (Vienna Drosophila Resource Centre; 60000), *y w* (MH), and isogenic DrosDel (MH). The control used for each mutant line is specified in Supplementary Table 1.

The *PGRP-LC^Δ5^*; *PGRP-LE^112^* double-mutant stock was generated from the single-mutant lines using a TM2/TM6b balancer stock, followed by intercrossing over six generations. Progeny were selected against balancer-associated phenotypes, and the resulting stock was maintained in-house. Double-mutant flies were compared to *y w* controls.

For GAL4-dependent overexpression and RNA interference (RNAi) experiments, virgin females carrying the Act5C-GAL4 driver were crossed with males carrying the corresponding UAS transgene or RNAi construct. The following lines were used: *PGRP-LE* RNAi (BDSC; 60038), UAS-*PGRP-LC* (BDSC; 30917), *PGRP-LC* RNAi (BDSC; 33383), UAS-*Relish* (BDSC; 55779), *Relish* RNAi (BDSC; 33661). Experimental progeny were selected using the relevant balancer-associated markers.

Crosses involving UAS-*dl* (BDSC; 9319), *dl* RNAi (BDSC; 32934), and UAS-*imd* (BDSC; 605774) did not yield viable progeny of the desired genotype with the Act5C-GAL4 driver. These lines were therefore crossed with a tub-GAL4, tub-GAL80^ts^ driver stock to allow temporal control of transgene expression. Virgin driver females were crossed with males carrying the corresponding UAS construct. Crosses were maintained at 25 °C for two days and subsequently transferred to 18 °C until adult eclosion. Adult progeny of the desired genotype were selected against the TM6B balancer and transferred to 29 °C for 24 hours to induce GAL4-dependent expression.

The *y sc v* TRiP control line was crossed with the corresponding Act5C-GAL4 or tub-GAL4, tub-GAL80^ts^ driver to generate control progeny. Full stock genotypes, sources, stock identifiers and experimental crosses are listed in Supplementary Table 1.

### Fly and tick cell infection

Systemic infection by intrathoracic injection was described before [43]. Briefly, adult flies were anaesthetised with CO_2_, positioned laterally through the lightly sclerotised region of the thorax between the pteropleuron and mesopleuron. Injections were performed using glass capillaries pulled with a P-2000 Laser-based puller (Sutter Instruments; United States). Capillaries were positioned on the Nanoject II automatic nanolitre injector (Drummond Scientific; United States). Each fly was injected with 69 nL of either bacterial solution or an equivalent volume of SPG, corresponding to approximately 3 x 10^4^ genome copies of *Ot*, 6 x 10^4^ genome copies of *Rr*, and 4 x 10^4^ genome copies of *Eh* per fly. Following injections, flies were maintained in vials throughout the experiments.

Survival following injection with bacteria or SPG was monitored daily for nine days using approximately 100 flies per experimental condition. Flies were transferred to fresh vials every four days. Bacterial growth following infection with *Ot*, *Rr* or *Eh* was monitored by sampling flies at 0, 2, 4, 6, and 9 days post-infection. At each time point, three replicates comprising five flies each were collected per experimental condition. Flies were kept at -20 °C until DNA extraction. Effect of sex on bacterial growth was assessed for *Ot* only (Supplementary Figure 1). To identify the timing of *Relish* peak and AMPs activation, gene expression was assessed in wild-type flies at 3, 6, 12, 24, and 48 h post-infection. Based on this time course, subsequent AMP expression was performed at 6 and 24 h post-infection. Following injection with SPG or bacteria, flies were maintained at 25 °C and snap-frozen in liquid nitrogen at designated time points. Three replicates were analysed for each condition and time point, with ten flies pooled per replicate. Flies were kept at -80 °C until RNA extraction.

ISE6 cells were infected with *Orientia*, *Rickettsia* or *Ehrlichia* at an MOI of 75 or supplemented with SPG as a control. At 6 h post-infection, the culture supernatant was removed, and cells were collected by centrifugation at maximum speed for 3 min. Cell pellets were snap-frozen in liquid nitrogen and stored at -80 °C until RNA extraction. The relative expression of *Croquemort*, *TAK1*, *Relish*, *Jun*, *Puckered*, and *Ctenidin* was measured by RT-qPCR. Six biological replicates were analysed per condition.

### DNA and RNA isolation

Genomic DNA was extracted from flies by first homogenising in 100 µL of extraction buffer (0.1 M Tris-HCl (pH 8.8), 0.01 M EDTA and 1% SDS). Homogenates were incubated at 70 °C for 30 min and subsequently cooled on ice. Proteins and cellular debris were precipitated by adding 14 µL of 8 M potassium acetate for each 100 µL of extraction buffer, followed by incubation on ice for 30 min. Samples were centrifuged at 20,000 × *g* for 2 min and air-dried for 15 min. Finally, the DNA was eluted in 30 µL of nuclease-free water. DNA concentration was measured using a NanoDrop spectrophotometer (Thermo Scientific).

Total RNA from flies and ISE6 was isolated using the RNeasy Mini Kit (Qiagen; Germany) according to the manufacturer’s instructions. RNA was eluted in 30 µL of nuclease-free water, and subsequently 1 µg was used for cDNA synthesis with QuantiTect Reverse Transcription according to the manufacturer’s instructions (Qiagen). cDNA was diluted 1:50 before real-time qPCR analysis.

### Quantification of bacterial abundance by qPCR

Bacterial abundance was assessed by qPCR using extracted genomic DNA as the template, as described before [44]. The bacterial target primers used for the quantification of *tsa47*, *17 kDa*, and *16S rRNA* genes of *Orientia*, *Rickettsia*, and *Ehrlichia* are listed in Supplementary Table 2. Briefly, each 20 µL reaction contained 1 µL of sample, 10 µL of 2x qPCRBIO Probe Mix Lo-Rox (PCR Biosystems Inc. #PB20.21-05; United Kingdom), and 0.2 µL of each of the forward and reverse primers (10 µM; Sigma-Aldrich), with the remaining volume adjusted using qPCR-grade water.

### Analysis of gene expression by RT-qPCR

The primers used to quantify *Relish* and AMP transcripts and tick-associated IMD- and JNK-signalling and antimicrobial defence are listed in Supplementary Table 3. Each reaction contained 10 µL of 2 x iTaq Universal SYBR Green Supermix (Qiagen), 0.2 µL each of the forward and reverse primers (10 µL), 8.6 µL of nuclease-free water, and 1 µL of diluted cDNA. The thermal cycling program consisted of an initial denaturation at 95 °C for 30 s, followed by 40 cycles of 95 °C for 5s and 60 °C for 30 s, with fluorescence measured at the end of each cycle. Melt curve analysis was subsequently performed from 60 to 95 °C in 0.5 °C increments, with a 5 s hold and fluorescence measurement at each increment. Each sample was analysed in two technical replicates. Target gene expression was normalised to the housekeeping gene *Rp49* in flies and actin in ISE6 cells. Fold changes relative to the control group were calculated using the 2^-ΔΔCq^ method.

### Growth of Orientia tsutsugamushi in Drosophila S2 cells

To determine whether *Orientia* infects and proliferates in S2 cells, 0.5 mL of S2 cells were seeded at 10% confluency on 48-well plates in Schneider’s *Drosophila* Medium supplemented with 10% foetal bovine serum (FBS). After two days, the culture medium was replaced with SDM medium containing 2% FBS to decrease host cell proliferation during infection. Cells were then infected with *Ot* at a MOI of 500 and centrifuged at 3000 × *g* for 30 min. Subsequently, the cells were incubated at 37 °C at 5% CO_2_ overnight and transferred to a 28 °C incubator the following day for the remainder of the experiment. The growth was monitored over 18 days. The cells were collected through scraping and subsequent centrifugation at 14,000 × *g* for 3 min to pellet host cells. The supernatant was discarded, and 200 µL of the alkaline lysis buffer was added. The samples were boiled at 95 °C for 30 min and stored at -20 °C until further use. The experiments were carried out with two biological replicates, each consisting of three technical replicates.

### Immunofluorescence Microscopy

Fluorescence microscopy was performed using *Drosophila* carrying a *Diptericin A*-GFP reporter to assess *Diptericin A* promoter activity upon infection. Whole flies from mock-infected and *Orientia*-infected groups were imaged at 3, 6, 12, and 24 h post-infection and GFP fluorescence was examined as a readout of reporter activation. A minimum of 20 flies were imaged per group with a Leica stereomicroscope MZ10F with a Leica DFC490 camera (Leica Microsystems, Germany) and a Lumen 200 GFP lamp (Prior Scientific, England). The images were captured with Leica Application Suite V4.

Samples for *Orientia* imaging in S2 were propagated in 48-well plates as described earlier. On the day of sampling, cells were resuspended and 2x diluted in SDM and seeded onto µ-Slide 8-well ibiTreat coverslips coated with 0.5 mg/mL Concanavalin A (AA Blocks; United States) as described before [45]. Cells were incubated for at least 2 h at 25 °C, then gently rinsed with PBS and fixed with 4% (w/v) formaldehyde (Thermo Scientific) for 30 min at room temperature. Cells were then washed three times with PBS and stored at 4 °C until imaging.

Cells were permeabilised on ice by incubating in absolute ethanol for 30 min, followed by 0.5% Triton X-100 for 30 min. A blocking step was performed at room temperature in the dark using PBS (pH 7.4) containing 1% bovine serum albumin for 30 min. The samples were then incubated at 4 °C overnight with an in-house-generated primary antibody, i.e., human monoclonal antibodies against TSA56, and in-house rabbit polyclonal antibodies against autotransporter proteins ScaA [46]. The samples were then incubated with a secondary antibody, i.e., goat-anti-rabbit Alexa Fluor Plus 555 (A32732, Thermo Scientific), and goat-anti-human Alexa Fluor 488 (A11006, Thermo Scientific) at a dilution of 1:500, supplemented with the nuclear stain 4’,6-diamidino-2-pgenylindole (DAPI; 1:1000; Adva Tech Group Inc., United States), and plasma membrane with HCS CellMask Deep Red (1:5,000; H32721A, Thermo Scientific) at 37 °C for 1 h. Samples were washed with PBS after each immunofluorescence labelling step. Samples were mounted using mounting medium (20 mM Tris, pH 8.0, 0.5% N-propyl-gallate, and 90% glycerol). *Ot* number of cells was quantified by counting a minimum of 20 cells for each time point. Each experiment included two biological replicates.

For analysis of Relish localisation, *O. tsutsugamushi-*infected S2 cells were fixed at 6 days post-infection, and uninfected S2 cells were included as controls. Relish was labelled with an anti-Relish primary antibody (RayBiotech; 130-10080). Bacteria were visualized by anti-TSA56 and nuclei were counterstained with DAPI. Cells were classified as having predominantly nuclear or cytoplasmic Relish based on the distribution of the anti-Relish signal relative to the DAPI-labelled nucleus. The proportion of cells with nuclear Relish was compared between groups using a two-sided Fisher’s exact test on pooled cell counts. The experiment was conducted using two biological replicates.

Imaging was performed on a Nikon Eclipse Ti2-E Inverted Microscope (Nikon, Japan) equipped with a PLAN Apo Lambda 100x Oil (numeric aperture: 1.45) objective plus intermediate magnification switching to 1.5x on the main body. A total of 405 nm, 488 nm, 555 nm, and 647 nm filters were applied with a Hamamatsu ORCA-Fusion Digital Camera C14440. *Z*-stack was performed from top to bottom, followed by maximum intensity projection and 2D deconvolution.

### Scanning electron microscopy (SEM) and transmission electron microscopy (TEM)

*Ot*-infected S2 cells at 6 days post-infection were fixed overnight at 4 °C in a solution containing 2% glutaraldehyde and 2% formaldehyde in 0.05 M sodium cacodylate buffer (pH 7.4) supplemented with 2 mM calcium chloride. Following fixation, samples were washed five times with 0.05 M sodium cacodylate buffer (pH 7.4) and post-fixed in a solution of 1% osmium tetroxide and 1.5% potassium ferricyanide in the same buffer for 3 days at 4 °C. After five washes in deionised water (DIW), samples were incubated with 0.1% (w/v) thiocarbohydrazide in DIW for 20 min at room temperature in the dark. This was followed by five DIW washes and a second osmication step using 2% osmium tetroxide in DIW for 1 h at room temperature. Samples were washed five times again in DIW and block-stained with 2% uranyl acetate in 0.05 M maleate buffer (pH 5.5) for 3 days at 4 °C. After a final series of five DIW washes, samples were dehydrated through a graded ethanol series (50%, 70%, 95%, 100%, 100% dry) and 100% dry acetonitrile, with three exchanges at each step for at least 5 min.

Infiltration was performed overnight in a 1:1 mixture of 100% dry acetonitrile and Quetol resin (without BDMA), followed by 3 days in 100% Quetol (without BDMA). Samples were then infiltrated for 5 days in 100% Quetol resin containing BDMA, with daily resin exchanges. The Quetol resin mixture consisted of 12 g Quetol 651, 15.7 g NSA (nonenyl succinic anhydride), 5.7 g MNA (methyl nadic anhydride), and 0.5 g BDMA (benzyldimethylamine; all reagents from TAAB). Samples were embedded and cured at 60 °C for 2 days.

For SEM imaging, thin sections (∼200 nm) were cut using a Leica Ultracut E ultramicrotome, placed on Melinex coverslips, and air-dried. Coverslips were mounted on aluminium SEM stubs using conductive carbon tabs, and edges were painted with conductive silver paint. Samples were sputter-coated with 30 nm carbon using a Quorum Q150T E carbon coater. Imaging was performed using a Verios 460 scanning electron microscope (FEI/Thermo Fisher) at 4 keV accelerating voltage and 0.2 nA probe current in backscatter mode, using the concentric backscatter detector (CBS) in immersion mode at a working distance of 3.5–4 mm. Stitched maps were acquired using FEI MAPS software with the default stitching profile and 5% image overlap.

For TEM imaging, ultra-thin sections (∼90 nm) were cut and collected on 300 mesh bare copper grids. Samples were imaged using a Tecnai G2 transmission electron microscope (FEI/Thermo Fisher) operated at 200 keV accelerating voltage. A 20 μm objective aperture was used to enhance image contrast. Images were acquired with an AMT digital camera.

### Validation of genetic crosses

Progeny from the GAL4-driver crosses were screened by PCR for the presence of UAS sequences using primers UAS-F (5′-GCAACTACTGAAATCTGCC-3′) and UAS-R (5′-TGTCCAATTATGTCACACCAC-3′). Each reaction contained 12.5 µL PerfeCTa master mix (QuantaBio; United States), 1 µL of each primer (10 µM), 9.5 µL nuclease-free water and template DNA. PCR was performed with an initial denaturation at 95 °C for 30 s, annealing at 58 °C for 30 s and extension at 72 °C for 30 s. A final extension at 72 °C for 5 min was followed by holding at 4 °C. PCR products were separated by electrophoresis on a 1% (w/v) agarose gel in Tris-borate-EDTA (TBE) buffer alongside a 1Kb Plus DNA Ladder (Invitrogen). The GAL4-UAS control served as a positive control, and *w^1118^*, and *Relish* mutant flies served as negative controls. The *PGRP-LC* overexpression cross was additionally confirmed by qPCR (Cq = 30).

### RNA interference in tick cells

Small interfering RNAs (siRNA) for *TAK1* and *Croquemort* and their scrambled controls (scRNA) were synthesised by Millipore Sigma with dTdT overhangs. ISE6 cells were transfected as described by O’Neal et al. [47]. Briefly, siRNAs were transfected into ISE6 cells using Lipofectamine 3000 (ThermoFisher). After 3 days, the cells were infected with *Ot* at an MOI of 50, and the bacterial growth was monitored by qPCR over the subsequent 8 days. At each sampling time point, a 100 µL aliquot was collected and mixed with 900 µL of alkaline lysis buffer. Samples were heated at 95 °C for 30 min and stored at -20 °C until qPCR analysis.

### Statistical analysis

All analyses were performed in R (version 4.2.1; R Core Team) using the tidyverse, readxl, ggtext and survival packages. Gene expression data were obtained from three replicates per condition and presented as floating bars spanning the minimum and maximum values, with a line at the mean. Expression in each infected group was compared with the matched mock-injected SPG control at the corresponding time point using Student’s *t*-test. Bacterial loads, expressed as genome copies, were log_10_-transformed before analysis and compared between each experimental genotype and its matched control genotype at each sampling day using Welch’s *t-*test. Summary statistics for load data are reported as the geometric mean with the standard deviation of log_10_-transformed values. Survival was analysed by the Mantel-Cox log-rank test, comparing each experimental genotype with its matched control genotype for a given bacterium, and comparing each infected group with the corresponding mock-infected arm of the same genotype. Significance was set at α = 0.05 and is indicated as * *P* ≤ 0.05, ** *P* ≤ 0.01, *** *P* ≤ 0.001, **** *P* ≤ 0.0001. *P* values are reported uncorrected for multiple comparisons.

## Acknowledgements

We thank Mark Hanson, Hansong Ma, Timothy Megraw and Tony Southall for providing *Drosophila* strains, and Frank Jiggins for insightful discussions; Adam Agbamu, Stavroula Petridi and Navaroshini Bala-Muraly for their assistance with fly experiments; We thank the Cambridge Fly Genetics Facility for fly food services. *Drosophila* stocks obtained from the Vienna Drosophila Resource Centre (VDRC) and from the Bloomington Drosophila Stock Center (BDSC; NIH P40OD018537) were used in this study.

JvdA was supported by a Wellcome Clinical Research Career Development Fellowship (219615/Z/19/Z), a UKRI BBSRC Responsive Mode Research Grant (BB/X00256X/1), a Wellcome Discovery Award (226653/Z/22/Z), and acknowledges core funding from the UKRI MRC to the MRC Mitochondrial Biology Unit (MC_UU_00028/8). JS was supported by a Wellcome Trust Senior Research Fellowship (224277/Z/21/Z). The funders had no role in study design, data collection and analysis, decision to publish, or preparation of the manuscript.

For the purpose of open access, the authors have applied a Creative Commons Attribution (CC BY) license to any author-accepted manuscript version arising from this submission.

